# Temperature-switchable synthetic transcription factors for tunable gene expression in yeast

**DOI:** 10.64898/2026.12.17.774552

**Authors:** Shanna Gu, Hugo Rietdijk, Patrick Nellen, Nicolas Gautron, Vincent Courdavault, Gita Naseri

## Abstract

We need gene expression systems that integrate a common pathway-level input with independent control over individual genes to engineer multienzyme pathways. In Saccharomyces cerevisiae, temperature-switchable synthetic transcription factors (ts-synTFs) have been developed by inserting engineered VMA1 inteins into the JUB1 DNA-binding domain, which is of plant origin, at cysteine sites that are active at the permissive temperature. Four design parameters, the intein sequence, the site of insertion, the activation domain, and the number of promoter binding sites, allow production of graded transcriptional outputs. At 23 °C, reporter expression is high, while at 37 °C it is strongly reduced; the most effective configuration gives a fluorescence level 3.3 times higher than that of the constitutive *TDH3* promoter, with no serious growth disadvantage in the strains that were tested. The chemical-free ts-synTFs control a nine-enzyme pathway that converts tabersonine into vindoline, a plant-derived alkaloid and precursor of the anticancer drugs vinblastine and vincristine, in yeast. Vindoline production reached 19.6 mg LlJ¹ in yeast shake-flask cultures grown at 23 °C. The modular separation of sensing, DNA recognition, and transcriptional output of the workflow provides a basis for introducing a temperature switch into other orthogonal DNA-binding domains or programmable regulators such as CRISPR/dCas.

## 1. Introduction

The genetic tractability, well-characterized metabolism, and established fermentation performance of *Saccharomyces cerevisiae* make it an important host for producing fuels, recombinant proteins, and natural products[1]. Applying yeast biosynthesis to structurally complex plant metabolites requires coordinating the expression of multiple heterologous enzymes while ensuring cell growth and pathway balance[2].

Many engineered pathways rely on a limited set of strong constitutive promoters[3], which couples pathway activity to biomass formation and provides limited control over the relative abundance of individual enzymes[4]. Inducible regulation enables separation of the growth and production phases[5], while orthogonal synthetic transcription factors (synTFs) can coordinate expression of a number of genes (via their cognate synthetic promoters) with minimal interference with endogenous metabolism[6]. A synthetic transcription factor usually includes a DNA-binding domain (DBD), an activation domain (AD), and a nuclear localization signal; the output of the promoter can then be modified by altering the number and structure of the binding sites[6a].

Chemical inducers provide convenient temporal control, but their cost and non-uniform delivery in large-scale cultures can complicate scale-up; therapeutic protein production may also require additional downstream steps to remove and monitor remaining inducer[7]. Alternative possibilities are provided by physical methods. Although light-sensitive systems can enable quick control, they do require lighting equipment and may be hard to operate uniformly in dense cultures[4]. Temperature can be altered directly at the culture level by means of ordinary fermentation equipment, which is why it is a desirable factor for regulating pathways on a large scale[8].

Temperature-switchable transcription in yeast was first engineered by placing *Drosophila* heat-shock elements upstream of the *CYC1* core promoter[9], followed by characterization of heat-shock elements in a yeast HSP70 promoter[10]. Peng et al. engineered a temperature-responsive GAL circuit by fusing the Mig1 repressor to a heat-inducible degron, the mouse dihydrofolate reductase (DHFR) domain, enabling gene activation at high temperature, 37°C[11]. Including this degron in GAL4 causes GAL4 activator degradation at 37°C, but enables low-temperature-dependent activation of GAL4-responsive promoters[8]. Temperature-sensitive VMA1 inteins were first inserted into the GAL4 DBD to control GAL4 activity in yeast, and this approach was later applied to alkaloid production using the L212P variant, which restored GAL4 activity through intein self-splicing at 25 °C[12]. These studies established temperature as a practical regulatory signal, but pathway engineering also requires independent adjustment of gene-specific expression levels under a shared input. Temperature is also a major determinant of protein folding and enzyme activity, and low temperatures are particularly relevant for heterologous plant enzymes[13]. Thus, temperature can act as both a regulatory input and a process parameter affecting pathway-enzyme performance.

Here, we insert engineered VMA1 inteins into the plant-origin JUB1 DBD to produce temperature-switchable synthetic transcription factors (ts-synTFs). By combining the intein sequence, insertion site, AD, and number of synthetic promoter binding sites, graded outputs are obtained at 23 °C, while activity is greatly reduced at 37 °C. The regulators are then used in a nine-enzyme pathway that converts tabersonine into vindoline, and by adjusting the amount of tabersonine 3-oxygenase (T3O) according to the metabolite levels, the extracellular concentration of vindoline is increased from 0.08 to about 19.6 mg L^−1^ at 23 °C. This study presents a generally applicable method for engineering temperature-switchable gene-regulation systems that separate growth from production and can be easily applied to other areas of synthetic biology, such as alternative DNA-binding platforms like dCas9-based regulators.

## 2. Results

### 2.1. Design of Temperature-Switchable Synthetic Transcription Factors

To create a temperature-switchable regulator, the plant-derived synTF architecture was adapted by fusing the JUB1 DBD to a nuclear localization signal and a yeast-compatible AD[6a]. Engineered variants of the intein from the catalytic subunit A (VMA1) of the *S. cerevisiae* V-type proton ATPase were inserted, along with short flanking extein sequences, into the JUB1 DBD[14]. The design was meant to interfere with DBD function if the intein was retained and to enable a continuous regulator to form after splicing at a lower temperature (see **Figure 1**). We then varied the intein variant, insertion position, AD, and number of promoter-binding sites as separate factors to adjust transcriptional output.

**Figure 1.**
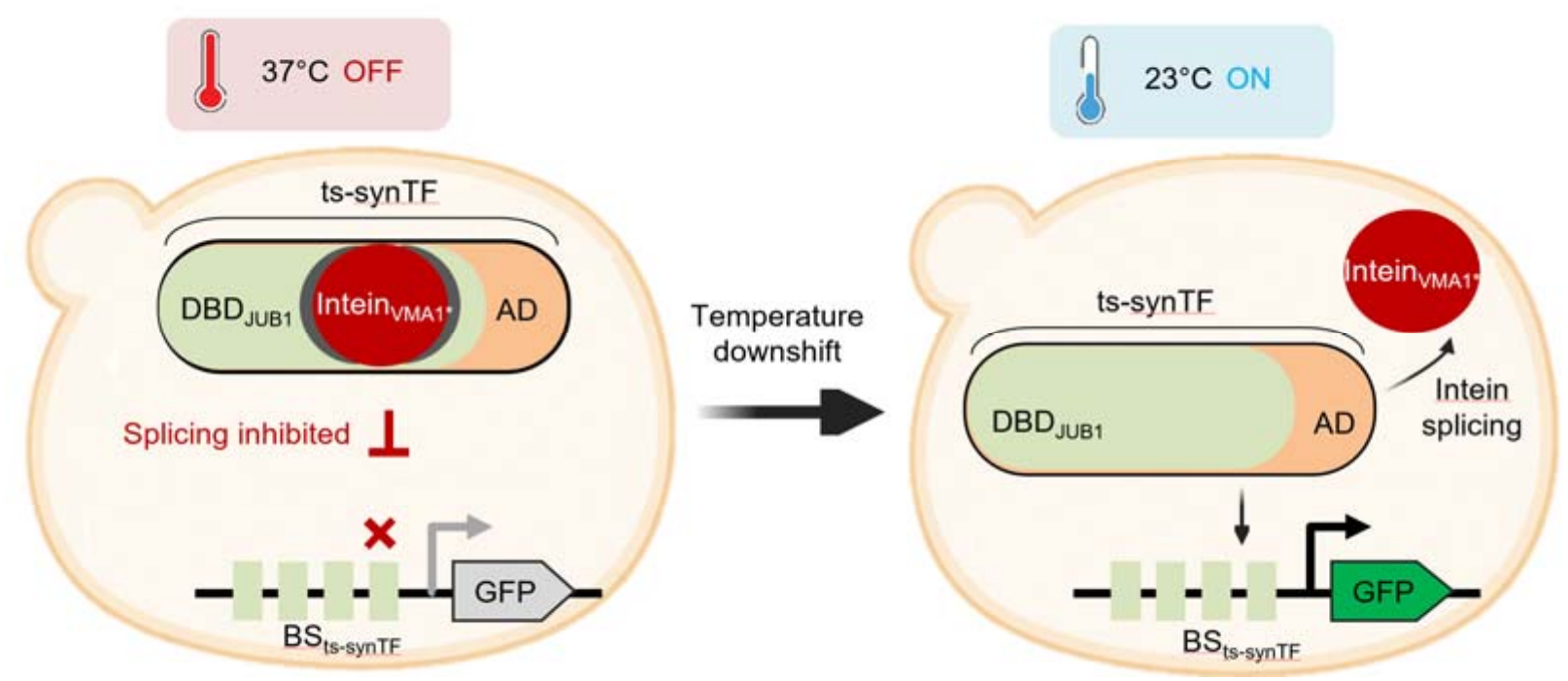
ts-synTF. A schematic illustration of the tunable ts-synTFs developed in this study. A synTF consists of Plant-DBDs from plant transcription factors fused to a yeast-compatible activation domain and situated downstream of an NLS[6a]. An engineered VMA1 intein is inserted into the extein residues previously inserted (the grey area between the intein and the DBD), blocking the DBD at high, non-permissive temperatures (shown on the left in the red panel). At low permissive temperatures (right, blue panel), intein splicing occurs, restoring ts-synTF function and allowing it to bind its specific BS upstream of a minimal *CYC1* promoter to recruit RNA polymerase and drive yeGFP expression. Short tripeptides, i) valine, tyrosine, glycine, and ii) glycine, glutamate, arginine, are inserted at the structurally sensitive cysteine residues within the JUB1 DBD in order to increase the local conformational flexibility and improve tunability. Abbreviations: DBD, DNA-binding domain; AD, activation domain; BS, binding site; yEGFP, yeast enhanced green fluorescent protein; VMA1 intein, *S. cerevisiae* V-type proton ATPase catalytic subunit A; ts-synTF, temperature switchable synthetic transcription factor; yeGFP, yeast-enhanced GFP.

### 2.2. Identification of Permissive Intein Insertion Sites

To engineer ts-synTFs, we focused on synTFs derived from the plant transcription factor JUB1, which exhibited strong inducible activation, low basal activity, and broad tunability across synthetic promoters[6a]. To identify suitable JUB1 insertion sites, we added the YVG (Tyr–Val–Gly) and GER (Gly–Glu–Arg) extein tripeptides around each native cysteine residue (C78, C114, C162, and C191). The cysteine residue was kept at the splice junction since intein splicing demands a nucleophilic residue to be present at this position[15]. In JUB1, all of the native cysteine sites, C78, C114, C162, and C191, were chosen. The C114 and C191 variants had previously been examined in a separate study concerned with synTF tuning, in which their increased transcriptional activity was reported[16]. The JUB1 variants thus obtained were fused to an N-terminal NLS and a C-terminal GAL4 AD and were then tested using yEGFP, which was controlled by four JUB1 binding sites located upstream of a minimal CYC1 promoter[6a]. As a control, wild-type (WT) was used as a negative control to determine background fluorescence levels (**Supplementary Figure S1a**) and to exclude a WT-like population from the GFP-positive population (**Supplementary Figure S1b**). Following genomic integration, relative to the unmodified JUB1 regulator, activity increased for the C114 and C191 variants, was largely preserved at C162, and decreased at C78 (**Figure 2a**). Applying ProDomino, a sequence-based model of domain-insertion tolerance[17], C191 received the highest score of all the cysteines that were tested (see **Figure 2b**). According to the results from the reporter assays, C114, C162, and C191 were chosen for intein insertion. Furthermore, we have shown that ProDomino[17] can be used for rationally identifying permissive insertion sites for proteins in a heterologous yeast system, with wider applications in protein engineering and in the design of synthetic circuits in yeast.

**Figure 2.**
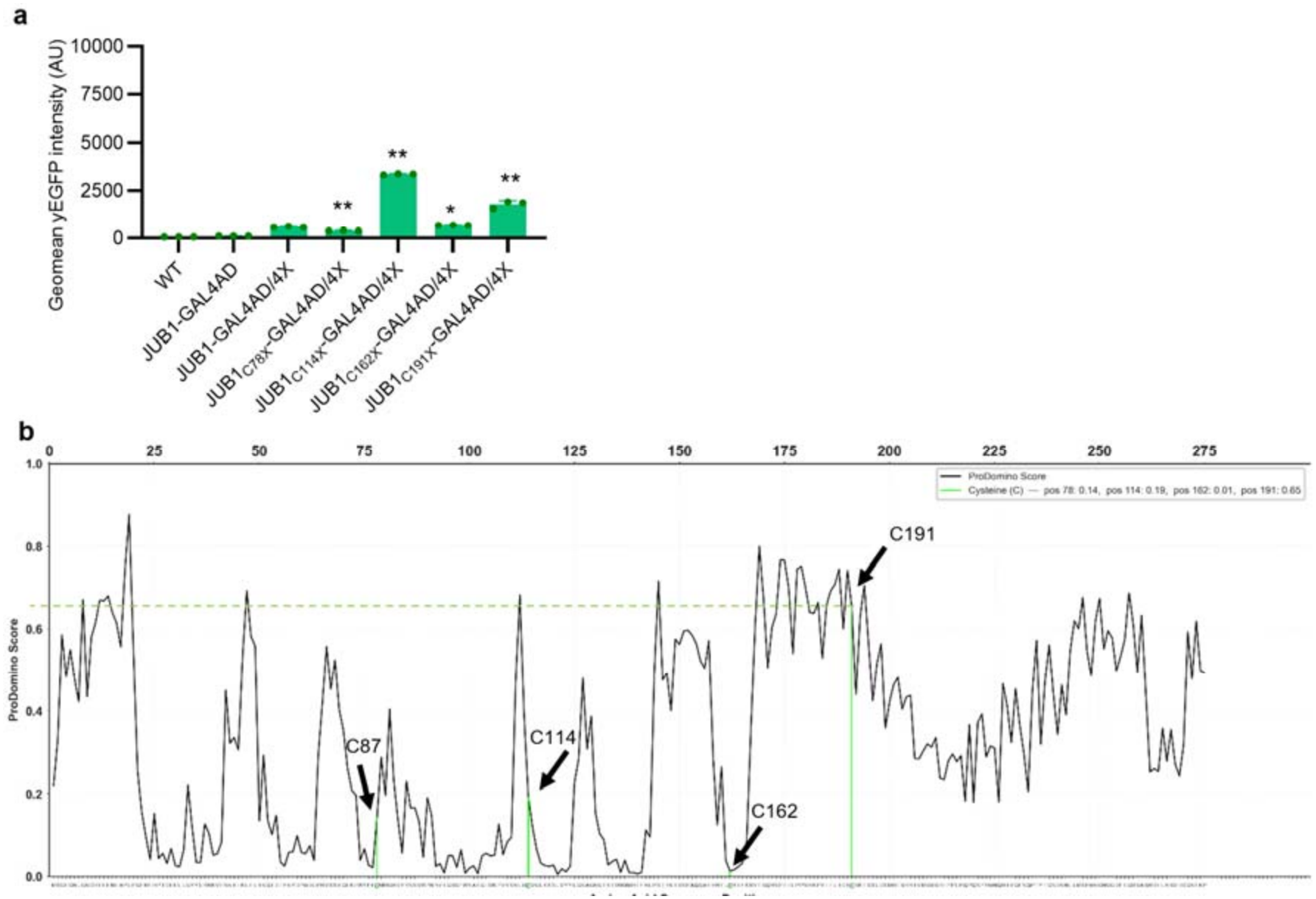
Functional assessment of cysteine insertion in JUB1-derived synTF. **a** The transcriptional activity of various JUB1-derived synTF variants in which the extein was inserted at selected cysteine residues was evaluated. The extein was introduced at the C78, C114, C162, or C191 positions within the DBD. The results showed that the activity was either maintained or increased as compared to that of the unmodified JUB1-derived synTF. As negative controls, strains WT and JUB1-GAL4AD, which contained the unmodified JUB1-derived synTF without a binding site upstream of yEGFP, were used, while as a positive control a strain named JUB1-GAL4AD-4X was employed, this strain containing the unmodified JUB1-derived synTF together with four copies of its binding site. The data are the geometric mean fluorescence intensity ± SD from three biological replicates. Asterisks denote statistically significant differences from JUB1-GAL44AD/4X (Student’s t-test; (∗) p < 0.05; (∗∗) p < 0.01). **b** ProDomino[17]. The insertion tolerance prediction score (0-1) for the JUB1 NAC domain is shown, with highlighted cysteine positions indicating areas predicted to allow local sequence insertion with minimal disruption to domain stability; the legend shows the cysteine insertion scores. Abbreviations: C, cysteine; WT, wild type; X, the extein comprises the tripeptides YVG (Tyr–Val–Gly) and GER (Gly–Glu–Arg)[16] at N- and C-termini of cysteins respectively; synTF, synthetic transcription factor; DBD, DNA-binding domain; JUB1, plant transcription factors of the NAC family[6a]; GAL4AD, yeast GAL4 activation domain; 4X, four copies of JUB1 binding site upstream of a *CYC1* minimal promoter controlling expression of yEGFP; yEGFP, yeast enhanced green fluorescent protein. Full data are shown in **Supplementary Data S1**.

### 2.3. Engineering Intein Variants for Temperature-Dependent Regulation

In order to adjust the temperature-dependent activity of VMA1_L212P_ intein[12b], we introduced substitutions in regions surrounding the conserved B and F motifs involved in protein splicing[18]. To this end, the residue at position T78 was changed to proline in order to obtain the intein^+^ form (VMA1_L212P/T78P_), the sequence D439–S440–D441 was substituted by GEP to produce the intein* form (VMA1_L212P/D439G/S440E/D441P_), and both of these modifications were combined to create the intein^+^* variant. Each of the variants was inserted at positions C114, C162, or C191 of JUB1 and was then tested at 23, 25, 34, and 37 °C using a yEGFP reporter that was regulated by four JUB1 binding sites (**Figure 3a**). The greatest separation in the results was found with the C191 construct, which gave about 80% reporter-positive cells at 23 °C, 30% at 34 °C, and 5% at 37 °C (**Figure 3b–h**). Accordingly, 23 °C and 37 °C were taken as the induced and non-induced conditions, respectively. The results indicate that the temperature response can be modified by both the intein sequence and the insertion site, although the reporter measurements do not allow distinction between effects on splicing, protein abundance, and DBD activity.

**Figure 3.**
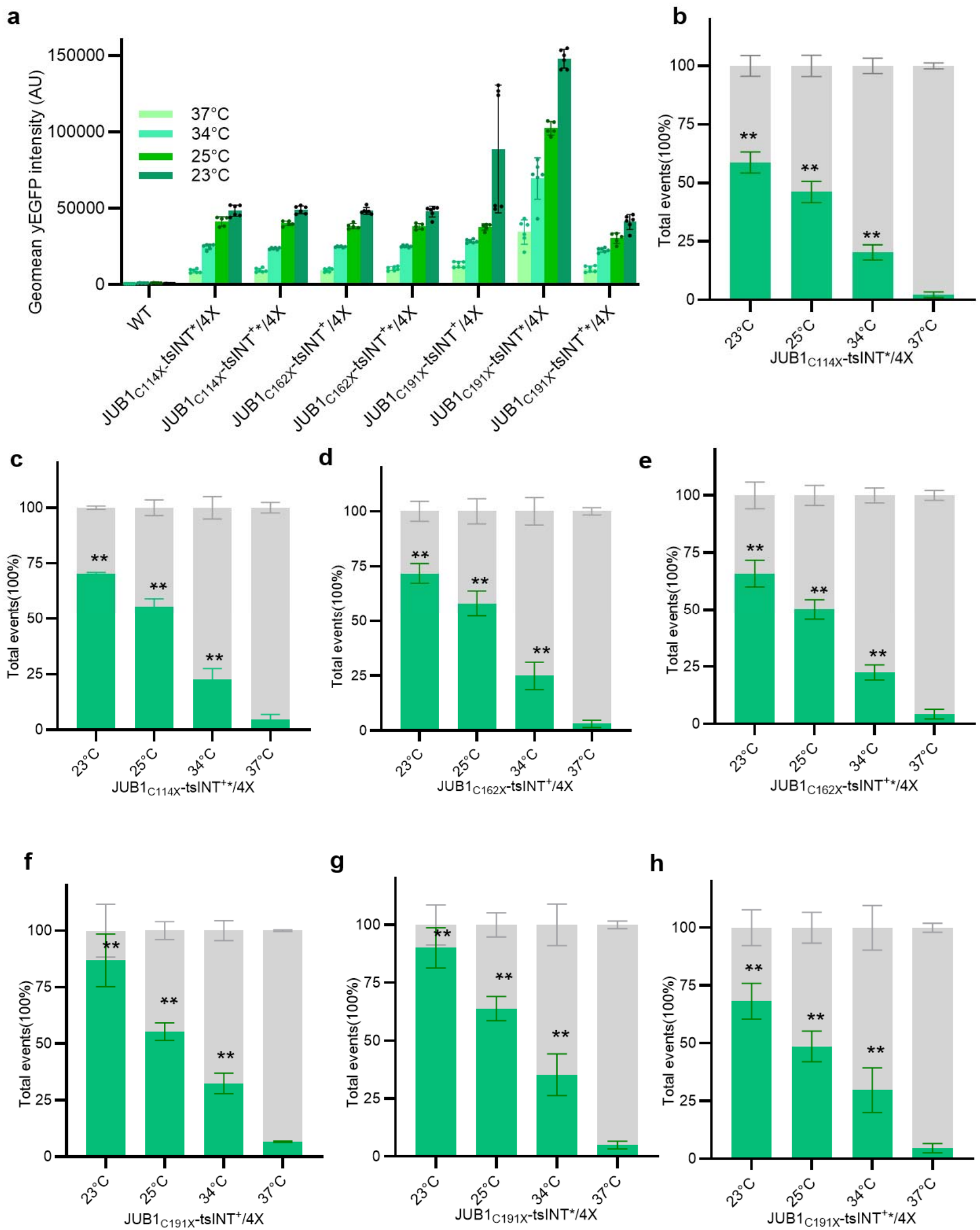
The effect of temperature on the activity of ts-synTFs that contain engineered VMA1 inteins. **a** The level of reporter activity for the ts-synTF variants at 23, 25, 34, and 37 °C. Data are geometric mean fluorescence intensities ± SD from two biological replicates, each with three technical replicates. **b–h** The proportions of reporter-positive and reporter-negative cells for each construct. At 23 °C (green), efficient intein excision restores synTF activity, while at 37 °C (grey), reduced splicing keeps ts-synTF mostly inactive. The data show the percentage of reporter-positive cells ± SD. Intein^+^ refers to VMA1_L212P/T78P_, intein* to VMA1_L212P/D439G/S440E/D441P_, and intein^+^* combines both sets of substitutions. The variants were inserted at positions JUB1 C114, C162, or C191. Asterisks indicate comparisons at 37 °C made using a Student’s *t*-test (\*\**P* < 0.01). Abbreviations: DBD, DNA-binding domain; ts-synTF, temperature-switchable synthetic transcription factor. The full data are given in **Supplementary Data S2**.

### 2.4. Expanding ts-synTF Output through Modular Design

To expand the accessible output range, temperature-switchable JUB1–intein variants were combined with ADs of GAL4[6a] or tripartite activator VP64-p65-Rta (VPR)[19]. Synthetic promoters which include one to six JUB1 binding sites were used. These combinations produced a range of reporter outputs (see **Figure 4**), showing that the choice of AD and promoter structure provides extra control beyond the intein sequence and insertion site. At 23 °C, reporter expression ranged from low to high, while most constructs showed considerably reduced activity at 37 °C. The most effective arrangement achieved about 3.3 times the fluorescence level produced by the constitutive *TDH3* promoter[20]. Hence, we regarded the collection as a series of temperature-switchable regulators which acted in a graded manner rather than as a simple binary switch.

**Figure 4.**
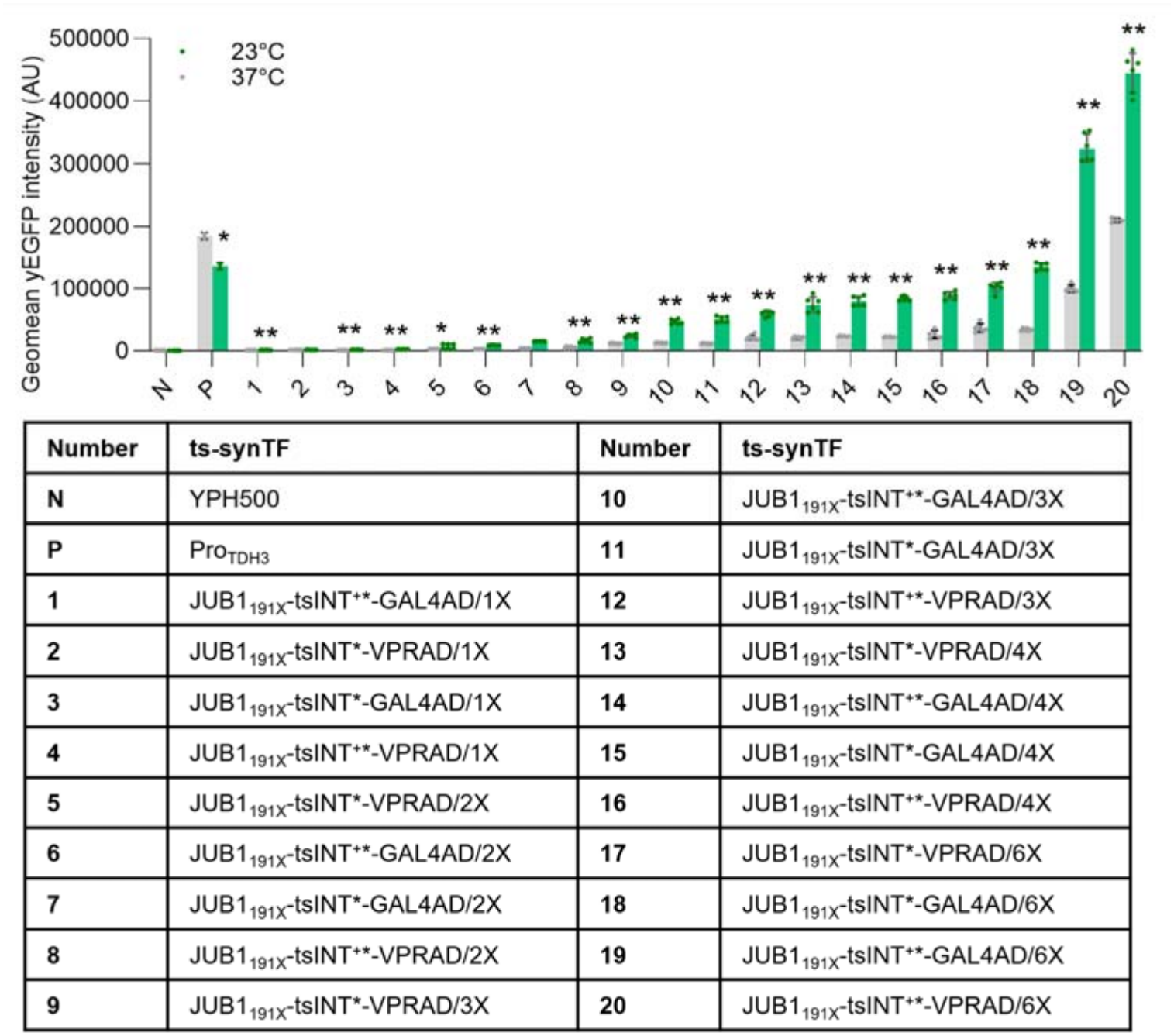
Modular tuning of temperature-switchable synTF output. Reporter activity of ts-synTF–promoter combinations at 23 °C (green) and 37 °C (gray). JUB1-based regulators carrying the indicated intein variants were combined with GAL4 or VPR ADs and promoters containing one to six JUB1 binding sites. YPH500 (N) was the negative control, and the constitutive *P*_TDH3_ promoter was the reference. The strongest construct reached approximately 3.3-fold the reporter activity of *P*_TDH3_. Data are means ± SD from two biological replicates, each measured with three technical replicates. Asterisks indicate differences between 23 and 37 °C (\**P* < 0.05; \*\**P* < 0.01). Numbers 1–20 correspond to the combinations shown below the graph. Abbreviations: AD, activation domain; AU, arbitrary units; BS, binding site; ts-synTF, temperature-switchable synthetic transcription factor; yEGFP, yeast-enhanced green fluorescent protein. Full data are provided in **Supplementary Data S3**.

In order to evaluate the growth effects, WT cells as well as various strains containing constructs 11, 14, and 18. These provided weak, intermediate, and strong reporter outputs, respectively, and were observed for 48 hours at 23, 30, and 37 °C. At 23 °C, the strains showed similar growth profiles and reached about the same final cell density; at 30 and 37°C, however, ts-synTF strains grew only slightly slower than WT cells (see **Supplementary Figure S2**). Thus, combining temperature-sensitive intein engineering with modular synTF and promoter design produced a set of regulators spanning a wide range of transcriptional strengths. This set enables gene expression to be adjusted by means of four design parameters: the intein variant, the site of intein insertion, the activation domain, and the promoter architecture, while still maintaining temperature-dependent control without causing a serious growth defect in the strains that were tested.

### 2.5. Temperature-Controlled Synthesis of Vindoline in Yeast

To test ts-synTFregulators in a complex pathway, we applied the ts-synTF system to the nine-enzyme conversion of tabersonine to vindoline in *S. cerevisiae*. Pathway output depends on the relative activity of individual steps, and imbalanced expression can lead to intermediate accumulation and diversion toward vindorosine[21]. For this reason, we substituted the constitutive promoters of the originally established pathway with compact synthetic promoters that included 2, 3, 4, or 6 JUB1 binding sites located upstream of a minimal *CYC1* promoter (see **Figure 5a**). The minimal promoter showed only low basal transcription and reduced the regulatory sequence needed to reconstruct the multigene pathway, whereas the JUB1 binding sites enabled temperature-dependent control via the ts-synTF. The number of binding sites was varied in order to achieve graded expression among the different steps of the pathway, with higher numbers of sites being allocated to the enzymes for which earlier studies had shown that increased expression or higher gene dosage improved pathway flux[21]. The strain that was obtained, VinGu-BS, included the promoter-engineered pathway but did not have the ts-synTF. To activate the pathway, we chose C191-based tsINT+* regulators fused to GAL4AD and VPRAD, since these regulators were among the strongest synTFs at 23 °C (as shown in the reporter assays) and produced different transcriptional outputs across the series of synthetic promoters. When these regulators were introduced, VinGu1.0 was obtained (**Fig. 5b**), and this strain was then further modified to include one and two additional copies of T3O, each under the control of a synthetic promoter containing six JUB1 binding sites, resulting in the strains called VinGu2.0 (**Fig. 5c**) and VinGu3.0 (**Fig. 5d**).

**Figure 5.**
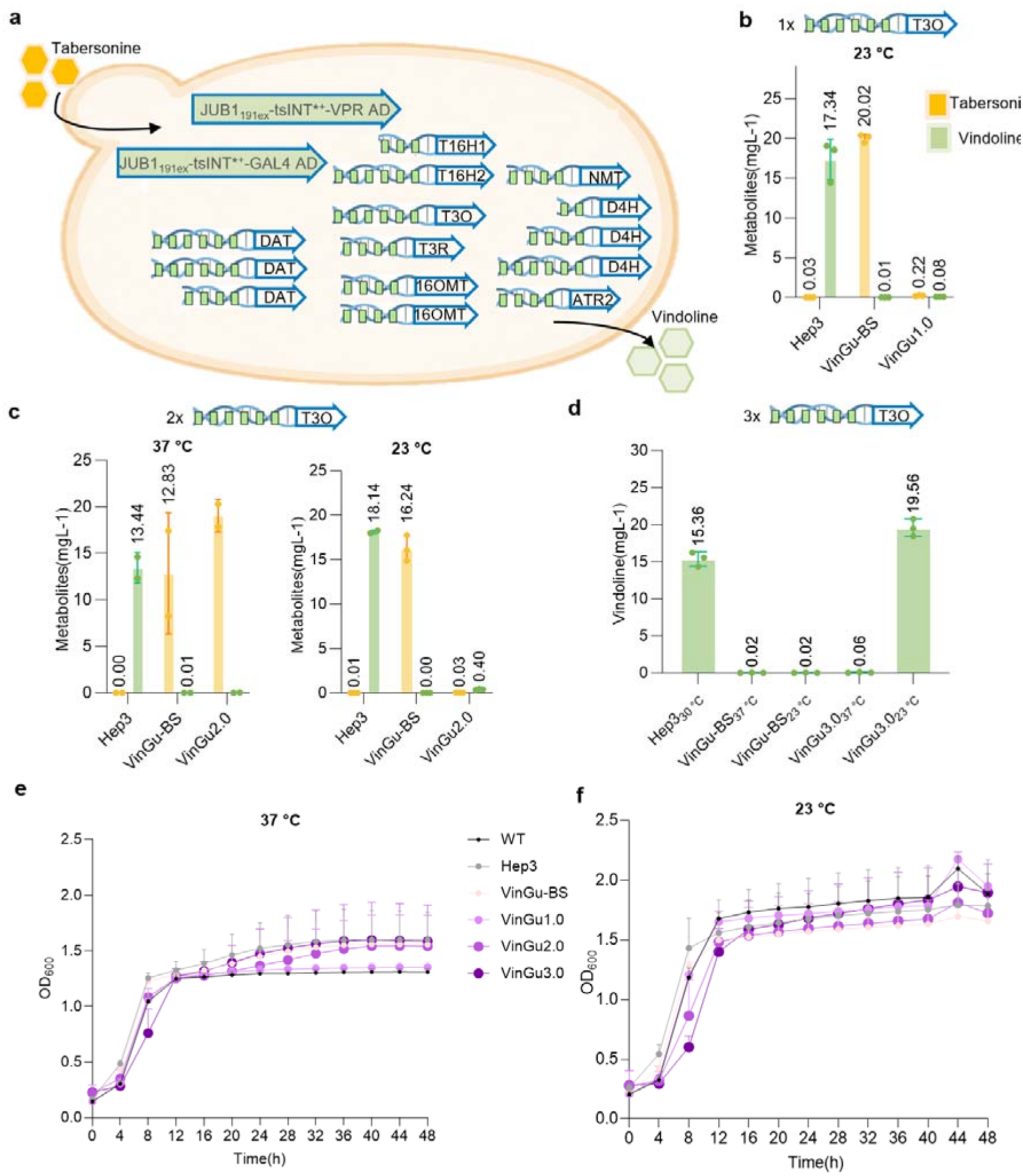
Temperature-controlled vindoline production by ts-synTFs in *S. cerevisiae*. **a** ts-synTF-regulated tabersonine-to-vindoline pathway. Constitutive promoters were replaced with synthetic promoters containing two to six JUB1 binding sites upstream of a minimal *CYC1* promoter. The pathway was regulated by C191-based intein^+^* synTFs fused to GAL4 or VPR ADs. **b** Extracellular tabersonine and vindoline after 120 h at 23 °C for Hep3, VinGu-BS, and VinGu1.0. **c** Extracellular tabersonine and vindoline in Hep3, VinGu-BS, and VinGu2.0 after 120 h at 37 or 23 °C. **d** Extracellular vindoline after 96 h in Hep3 at 30 °C and in VinGu-BS and VinGu3.0 at 37 or 23 °C.

After feeding the VinGu 1.0 cells with approximately 40 mg L⁻¹ (125 µM) tabersonine, we measured metabolite concentrations after 120 h. At 23 °C, VinGu-BS retained 20.02 mg L⁻¹ tabersonine and produced only 0.01 mg L⁻¹ extracellular vindoline, consistent with low basal expression from the synthetic promoters (**Fig. 5b**). In VinGu1.0, residual tabersonine decreased to 0.22 mg L⁻¹, indicating activation of the pathway by the ts-synTF; however, extracellular vindoline reached only 0.08 mg L⁻¹. Metabolite profiling revealed accumulation of approximately 23 mg L⁻¹ 16-methoxytabersonine (**Supplementary Fig. S3**), suggesting that flux through the T3O-dependent step to consume it was insufficient. At 23 °C, for strain VinGu2.0, remaining tabersonine decreased to 0.03 mg L⁻¹ and extracellular vindoline increased to 0.40 mg L⁻¹ (**Fig. 5c** and **Supplementary Fig. S4**), comparable to the approximately 0.42 mg L⁻¹ reported for VSY015 strain[21a]. Increasing T3O dosage also reduced 16-methoxytabersonine accumulation (**Supplementary Fig. S5**). The low vindoline production of VinGu2.0 at 37 °C was consistent with the OFF state of the ts-synTF system. The control Hep3 strain, a previously established high-producing strain with constitutive expression of the tabersonine-to-vindoline pathway[21b], produced more vindoline than VinGu1.0 and VinGu2.0 (Fig. 5b,c). The metabolite profiles were similar after 96 h and 120 h (**Fig. 5c**, **Supplementary Fig. S4**, and **Supplementary Fig. S5**).

Because 16-methoxytabersonine still accumulated in VinGu2.0, we introduced a third T3O copy to generate VinGu3.0. At 23 °C, the vindoline concentration in VinGu3.0 culture supernatant extracts reached approximately 19.6 mg L⁻¹ (**Fig. 5d**), 27% higher than that of the Hep3 reference strain with constitutive expression grown at 30 °C in the same medium. Moreover, at 37 °C, VinGu3.0 produced only 0.06 mg L⁻¹ vindoline, indicating that temperature-dependent regulation of vindoline production was retained after the introduction of the third T3O copy. All tested strains continued to accumulate biomass at both temperatures (**Fig. 5e,f**). VinGu2.0 and VinGu3.0 showed slower early growth, most clearly at 23 °C; however, by 48 h, the OD_600_ values of all VinGu strains were within the range observed for WT, Hep3, and VinGu-BS.

Growth profiles of WT, Hep3, VinGu-BS, VinGu1.0, VinGu2.0, and VinGu3.0 at **e** 37 °C and **f** 23 °C, measured as OD_600_ over 48 h. Point data represent the mean ± SD from three biological replicates. Hep3[21b] carries the constitutively regulated vindoline pathway; VinGu-BS carries the synthetic-promoter pathway without ts-synTFs; VinGu2.0 carries the temperature-switchable synTFs and corresponding synthetic promoter-derived vindoline pathway genes, plus one copy of *T3O* controlled by a synthetic promoter carrying six copies of a synTF binding site (see **Table 1**). Orange, tabersonine; green, vindoline. Bars represent means; individual points represent biological replicates, and error bars indicate ± SD. Values above bars indicate mean concentrations (mg L⁻¹). Abbreviations: BS, binding site; GAL4AD, GAL4 activation domain; OD_600_, optical density at 600 nm; T3O, tabersonine 3-oxygenase; ts-synTF, temperature-switchable synthetic transcription factor; VPRAD, VPR activation domain; WT, wild type. Full data are shown in **Supplementary Data S4**.

**Table 1.**
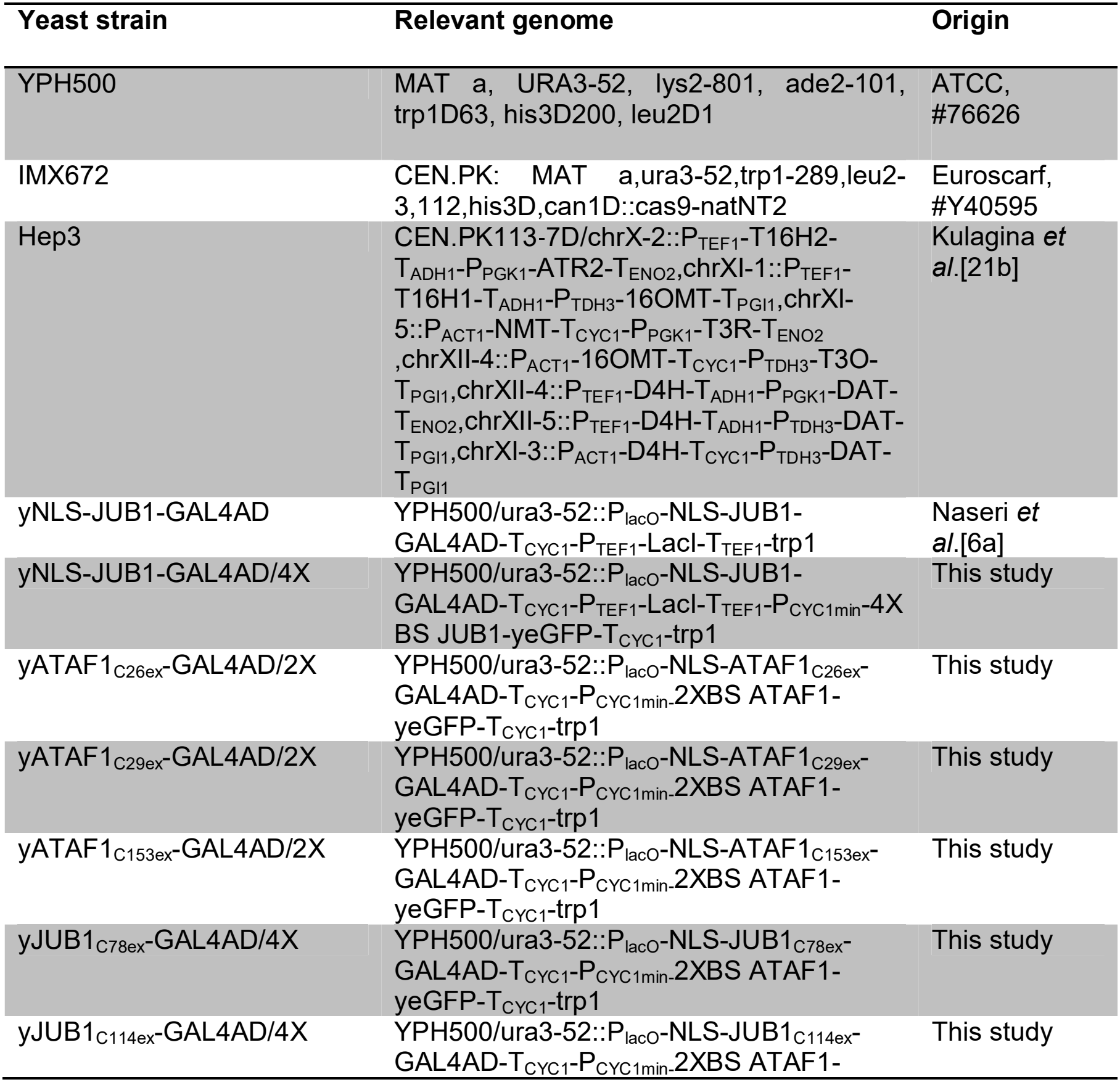
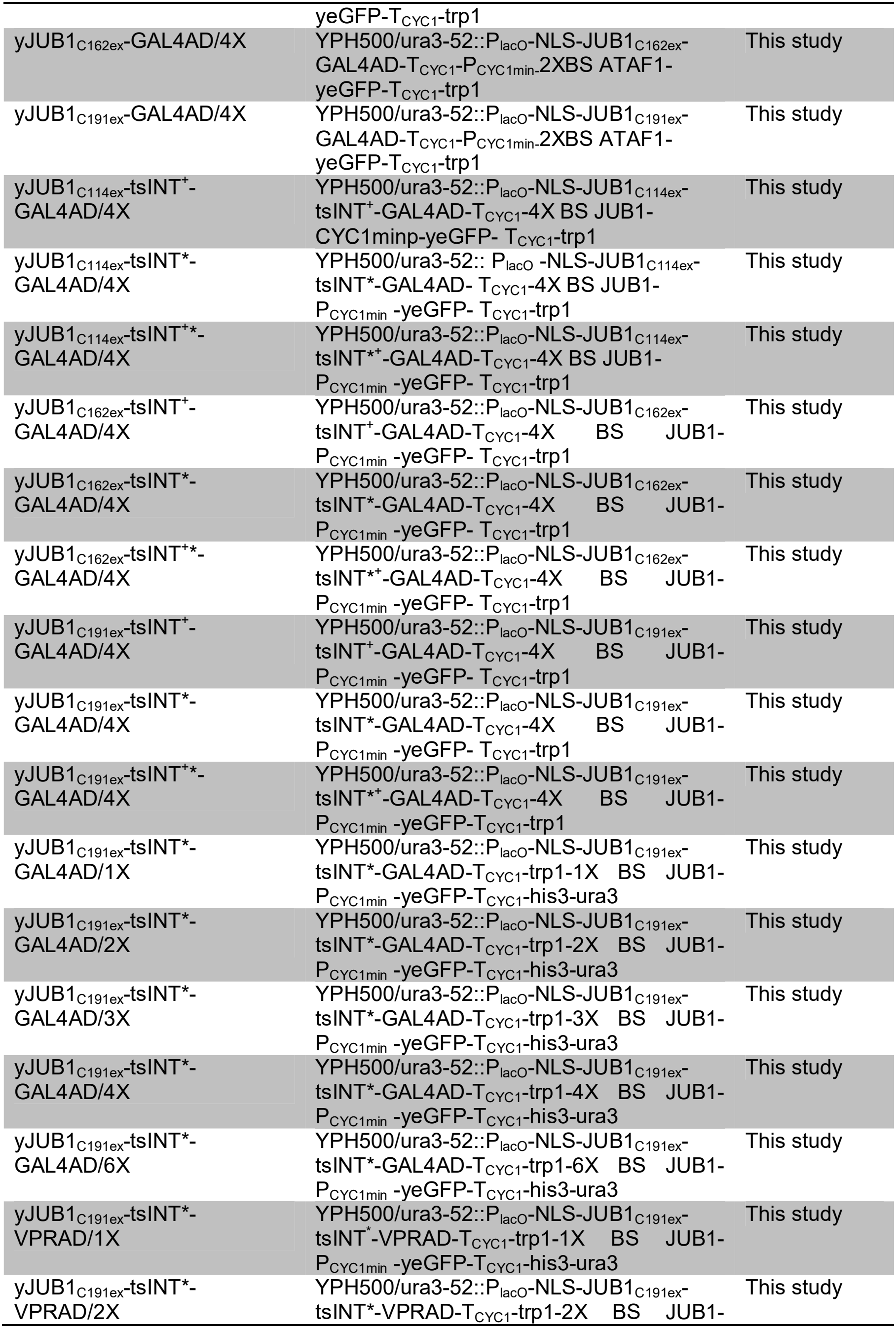
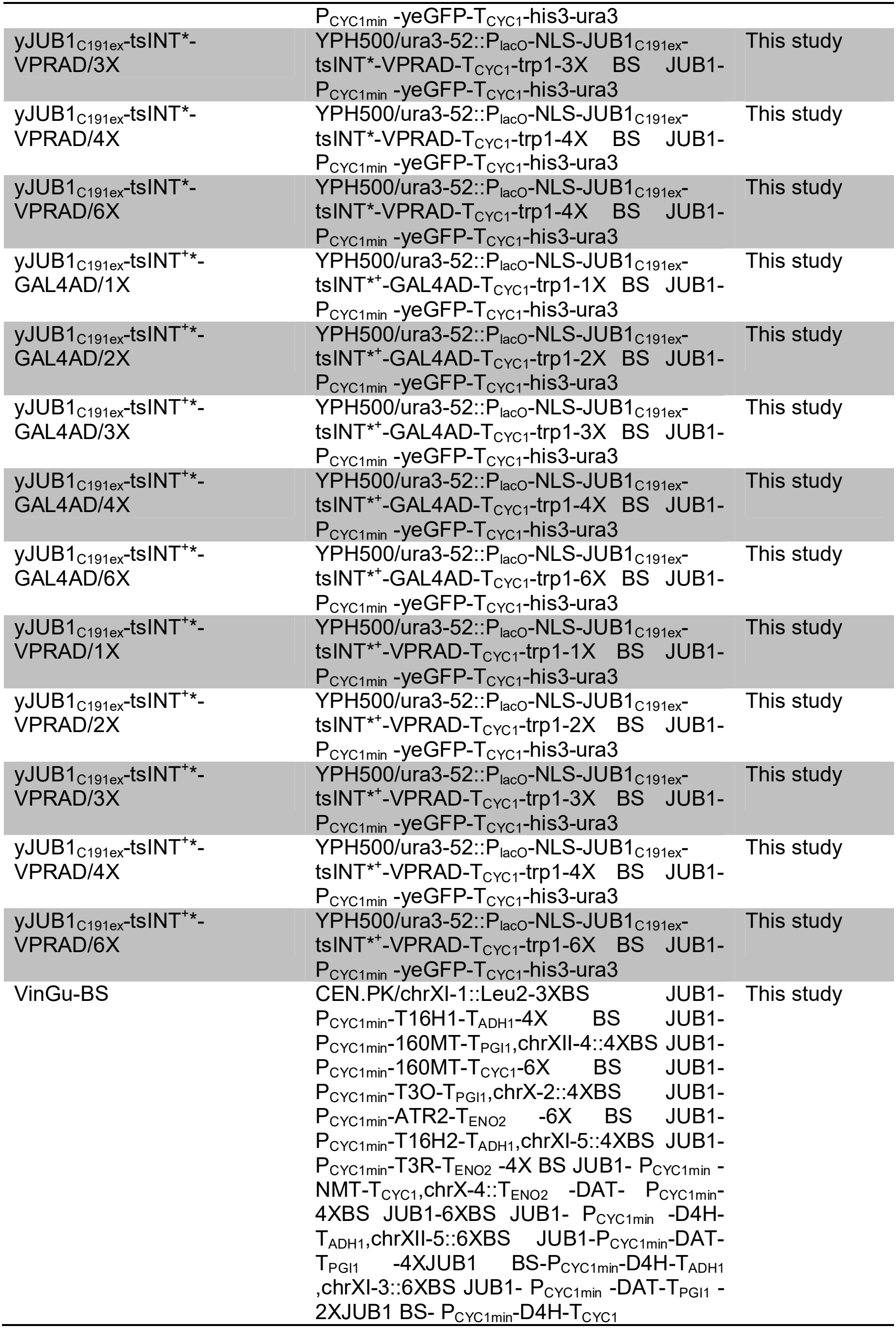
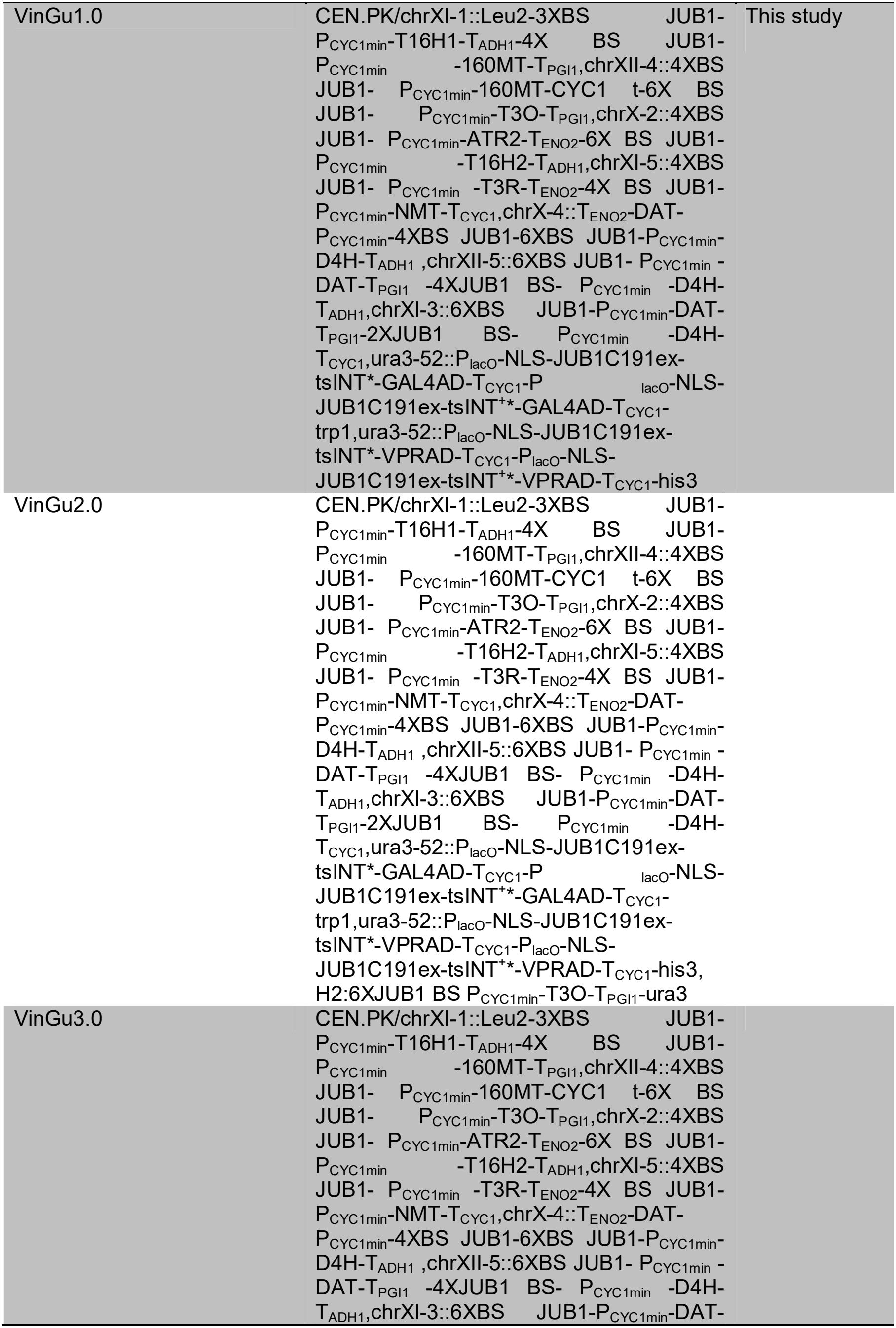
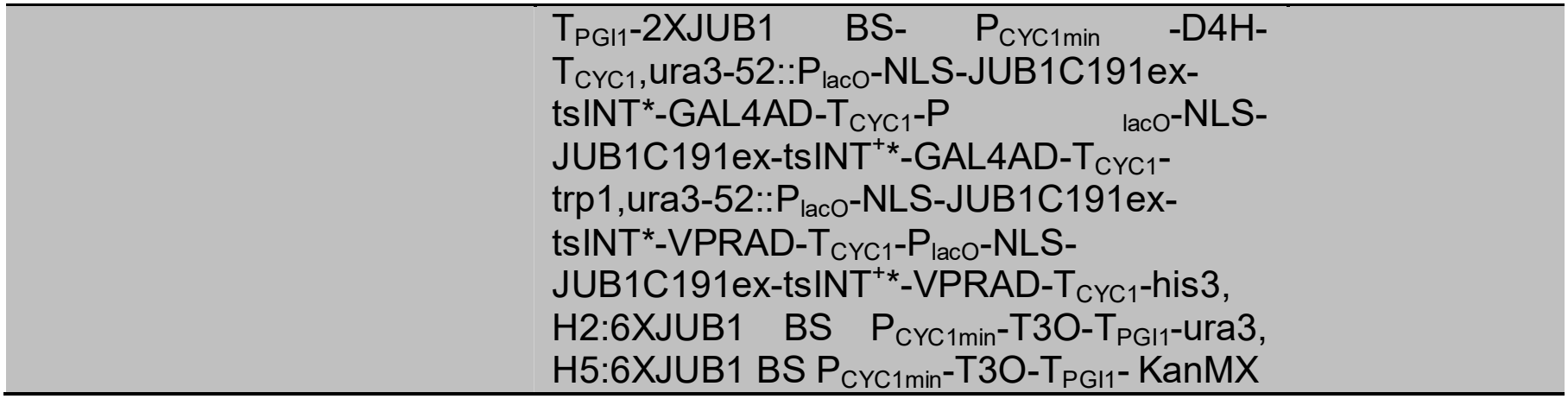
List of parental *S. cerevisiae* strains used in this study.

## 3. Discussion

Coordinating pathway induction with the expression requirements of individual enzymes remains a challenge in metabolic engineering[22]. Lower cultivation temperatures can improve the activity of some heterologous plant enzymes[13], while delayed induction could reduce the burden during biomass accumulation[5]. Temperature-sensitive inteins were previously used to control GAL4 activity in yeast by Zeidler et al.[12a], and this approach was subsequently applied to alkaloid production by Gou et al.[12b].

The central question of our study was whether conditional protein splicing can be incorporated into an orthogonal synthetic transcription factor to combine pathway-level temperature control with gene-specific expression levels. We therefore engineered ts-synTFs by inserting VMA1 inteins into JUB1, a plant-derived DBD with cognate synthetic promoters. The main advances of the study are: i) a stepwise workflow for introducing temperature responsiveness into a heterologous synTF with high transcriptional activity at 23 °C and strongly reduced activity at 37 °C; ii) combining the intein variants and insertion sites with GAL4 or VPR activation domains and promoters containing one to six JUB1 binding sites generated a graded collection of regulators. The strongest configuration reached approximately 3.3-fold the activity of the constitutive strong yeast *TDH3* promoter[20]; iii) the ts-synTFs controlled vindoline production in *S. cerevisiae*, reaching approximately 19.6 mg LlJ¹ at 23 °C in shake-flask culture. Previous studies reported 16.5 mg LlJ¹ in shake flasks[21a] and 266 mg LlJ¹ in an optimized fed-batch bioreactor[21b] under different cultivation and feeding conditions. The vindoline pathway provided a test of whether these regulators could support a complex biosynthetic process. Conversion from tabersonine requires multiple enzymatic steps, including P450-dependent reactions, and is sensitive to expression imbalance and diversion toward competing products such as vindorosine[21]. Partial recovery of tabersonine in control cultures nevertheless limits interpretation of conversion efficiency; a corrected yield requires recovery measurements and a molar balance of substrate and products.

The introduced framework here allows several pathway genes to respond to one physical input while maintaining different expression levels across the pathway. For synthetic biology, it provides a route to combine chemical-free induction with pathway balancing rather than using temperature only as a binary ON/OFF signal. The modular separation of sensing, DNA recognition, and transcriptional output also provides a basis for extending temperature responsiveness to other heterologous DBDs[6a] or programmable regulators such as CRISPR/dCas[23] and could be extended to other hosts, including the yeast *Pichia pastoris* and the bacterium *Escherichia coli*, in which we previously showed that plant-derived synTFs are functional[24]. Direct quantification of spliced and unspliced regulators would further clarify how the engineered residues determine temperature responsiveness. To further increase pathway output, combinatorial variation of binding-site copy numbers across the pathway[25] could generate strain libraries with different enzyme-expression ratios and provide a systematic route to further pathway balancing. Temperature-shift experiments within a single culture are now needed to determine whether expression can be scheduled between biomass accumulation and production. Cooling should promote splicing and activation of newly synthesized synTFs, whereas warming should favor intein retention in newly synthesized regulators. Although intein excision is irreversible at the protein level, transcriptional output may nevertheless be reversible at the culture level as pre-existing active synTFs and pathway enzymes are degraded or diluted. Automated bioreactors[26] that monitor biomass in real time could initiate temperature shifts at defined cell densities and evaluate single-shift, repeated-shift, two-stage, and fed-batch cultivation strategies. Implementing the resulting induction protocol in controlled bioreactor fermentations, including at higher cell densities, could provide further gains in volumetric productivity. Together, this work establishes engineered intein-based ts-synTFs as a modular strategy for coupling a chemical-free, process-relevant input to orthogonal and tunable multigene regulation, thereby extending temperature control from a binary switch to a pathway-balancing tool for synthetic biology.

## 4. Experimental Section

### 4.1. General

Plasmids were constructed by NEBuilder HiFi DNA assembly (New England Biolabs, Frankfurt am Main, Germany). The strains used in this study are listed in **Table 1**. Primer and plasmid sequences are given in **Supplementary Table S1** and **Supplementary Table S2,** respectively. The **Supplementary Information** provides methods for plasmid and strain construction. PCR amplifications were done using Q5 DNA Polymerase (New England Biolabs, Frankfurt am Main, Germany), or PrimeSTAR GXL DNA Polymerase (Takara Bio, Saint-Germain-en-Laye, France). Amplified DNA parts were gel-purified prior to Sanger sequencing. All primers and oligonucleotides were ordered from IDT (Integrated DNA Technologies Inc., Dessau-Rosslau, Germany). All constructs were confirmed by sequencing (Microsynth Seqlab, Goettingen, Germany).

Plasmids were transformed into *Escherichia coli* NEB 5α (New England Biolabs). We grew strains in Luria-Bertani (LB) medium with an appropriate *E. coli* selection marker at 37°C. Competent yeast cells and genetic transformation with plasmids or linearized DNA fragments were performed using the LiAc/SS carrier DNA/PEG method[27]. All strains were grown at 30°C in yeast extract peptone dextrose adenine (YPDA)-rich medium or in appropriate synthetic complete (SC) media. We verified the transformation by colony PCR followed by sequencing.

### 4.2. Flow cytometry characterization of temperature-switchable synTF activity and data analysis

To characterize extein insertion at cysteine sites in synthetic transcription factors (synTFs), we first cultured yeast cells overnight in selective medium at 30 °C. We then diluted the cultures into fresh medium to an initial OD_600_lJlJ=lJlJ0.2 and grew them for 16–18 h before analysis. We measured yEGFP fluorescence using a Cytek Aurora CS cytometer, with a minimum of 10,000 cells per sample to assess transcriptional activity. The geometric mean of yEGFP fluorescence was calculated in FlowJo.

For temperature-dependent characterization of intein-regulated synTFs, constructs containing both the synTF and reporter module on a single plasmid were initially tested. Cells were cultured at 25 °C and 30 °C for 40 h, following previously reported conditions[12b]. For further optimization, we adjusted cultivation temperatures to 23 °C, 25 °C, 34 °C, and 37 °C and reduced the cultivation time to 30 h. We harvested cells and analyzed them by flow cytometry under the same conditions described above.

### 4.3. Vindoline culture conditions

Yeast strains were cultured under small-scale fermentation conditions for vindoline production. Single colonies were inoculated into 5 mL YPD and grown overnight at 30 °C with shaking at 180 rpm. The next morning, 3 mL of the overnight culture was transferred into 27 mL fresh YPD in a 250 mL baffled Erlenmeyer flask and grown for approximately 10 h at 30 °C and 120 rpm. The culture was then adjusted to an OD600 of 5 and used to inoculate the production cultures. Production cultures were carried out in 30 mL of 1× YP medium containing 20 g/L glucose and 125 µM tabersonine. The YP medium consisted of 10 g/L yeast extract and 20 g/L bovine muscle peptone (BovMP). Cultures were inoculated at an initial OD600 of 0.5 and incubated at either 23 °C or 37 °C with shaking at 120 rpm. After 24 h, 1.5 mL of sterile 40% (w/v) glucose was added to each culture. Starting at 48 h, 3 mL of YP 5X D 10X feeding medium was added every 24 h. The feeding medium contained 100 g/L peptone, 50 g/L yeast extract, and 200 g/L glucose. Samples of 1 mL were collected every 24 h for offline analysis, cultivation was continued for a total of 96 or 120 h.

### 4.4. HPLC and LC–MS analysis

Extracellular metabolites were extracted as described by Kulagina et al. [21b], with minor modifications. Culture samples were centrifuged at 7,000 × g for 10 min to remove cells. A 100 µL aliquot of each supernatant was mixed with 1.9 mL of methanol, vortexed, and centrifuged at 20,000 × g for 15 min. The clarified methanolic extracts were stored at −20 °C until analysis.

For the first two fermentation experiments (**Fig. 5b,c**), samples were analyzed using an ACQUITY UPLC system coupled to an SQD mass spectrometer equipped with an electrospray ionization source (Waters). Samples (5 µL) were injected onto an ACQUITY UPLC HSS T3 C18 column (150 × 2.1 mm, 1.8 µm) maintained at 55 °C. Elution was performed at 0.4 mL min⁻¹ using solvent A, 0.1% (v/v) formic acid in water, and solvent B, 0.1% (v/v) formic acid in acetonitrile, with an 8-min linear gradient from 10% to 24% solvent B. The capillary and cone voltages were set to 3,000 and 30 V, respectively, and the cone and desolvation gas flow rates were 60 and 800 L h⁻¹, respectively. Data were acquired in positive-ion mode. Tabersonine and vindoline were monitored as [M + H]⁺ ions at m/z 337 and 457, respectively, identified by comparison with authentic standards, and quantified using compound-specific calibration curves. The pathway intermediates were tentatively identified based on their retention times and [M + H]⁺ ions, with reference to the LC–MS/MS characterization reported by Kulagina et al. [21b]. In the absence of authentic standards, 16-hydroxytabersonine, 16-methoxytabersonine, 16-methoxytabersonine imine alcohol, 16-methoxy-2,3-dihydro-3-hydroxytabersonine, desacetoxyvindoline, and deacetylvindoline were semi-quantified using the tabersonine calibration curve and reported as tabersonine equivalents. Vindorosine was semi-quantified using the vindoline calibration curve and reported as vindoline equivalents.

For the final fermentation experiment (**Fig. 5d**), chromatographic separation was performed on an HSS T3 C18 column (1.8 µm) maintained at 55 °C, with a flow rate of 0.4 mL min⁻¹. Solvents A and B contained 0.2% (v/v) formic acid in water and acetonitrile, respectively. Solvent B was increased linearly from 10% to 52.5% over 10 min and then to 100% over 1 min. The column was held at 100% B for 4 min, returned to 10% B over 1 min, and equilibrated for 4 min. Metabolites were analyzed using a QTRAP mass spectrometer (SCIEX) operated in positive-ion scheduled multiple reaction monitoring (MRM) mode. Compounds were identified based on their retention times and the relative intensities of the quantifier and qualifier transitions. Metabolites were quantified using compound-specific calibration curves prepared with authentic standards at concentrations ranging from 0.5 to 100 ng mL⁻¹. Selected samples were further analyzed by high-resolution MS/MS using a Q Exactive Plus mass spectrometer (Thermo Fisher Scientific).

### 4.5. Growth assays of vindoline-producing strains

Growth curves of wild-type CEN.PK, Hep3[21b], VinGu1.0, VinGu2.0, VinGu3.0, and VinGu-BS were monitored to evaluate the effect of ATF expression under different temperature conditions. We prepared pre-cultures by inoculating single colonies into 1 mL YPD medium and incubating overnight at 30 °C with shaking at 200 rpm. Main cultures were initiated by transferring the pre-cultures into fresh YPD medium to a final volume of 1 mL. We incubated cultures at 23 °C or 37 °C with shaking at 200 rpm. We monitored cell growth by measuring OD_600_ every 4 h for 48 h using a Tecan microplate reader.

### 4.6. Computational insertion site prediction

Per-residue domain insertion tolerance scores for JUB1 were computed using the ‘ProDomino’ model[17]. Briefly, we first embedded the full-length protein sequence using the ESM-2 3B parameter language model[29] (esm2_t36_3B_UR50D; 2,560-dimensional per-residue representations extracted from layer 36; CLS and EOS tokens excluded), run on a CPU in inference mode. The resulting per-residue embedding matrix was passed to the published ProDomino MLP prediction head checkpoint, which outputs a continuous insertion tolerance score (‘ProDomino Score’) between 0 and 1 for each amino acid position. Higher scores indicate positions predicted to tolerate domain insertion without disrupting protein function. Cysteine residues and their scores were annotated afterward, and their predicted scores were extracted for display. We visualized the results using the matplotlib and seaborn Python packages.

## Author contributions

GN conceived and supervised the project. SG conducted the experimental work, designed and performed the experiments, and analyzed the data. HR contributed to synTF characterization. PN predicted the intein insertion sites within synTF. VC supported the vindoline pathway engineering. VC and NG performed and analyzed the chromatography experiments. GN and SG wrote the manuscript. All authors take full responsibility for the content of the paper.

## Acknowledgements

We thank Neel H. Shah (Department of Chemistry, Columbia University, New York, USA) for his constructive feedback on intein sequence design and Dr. Ute Bertsche (Mass Spectrometry Core Facility, University of Hohenheim, Stuttgart, Germany) for LC–MS analysis of vindoline production samples. Gita Naseri acknowledges support from the Institute for Biology, Humboldt-Universität zu Berlin, and funding from the German Research Foundation (DFG) through the Emmy Noether Programme (NA 1650/4-1).

## Data Availability Statement

The data supporting the findings of this study are available within the article and its Supporting Information. Additional raw data are available from the corresponding author upon reasonable request. Plasmids pSG24–pSG30, pSG33, and pSG34 have been deposited to Addgene under plasmid IDs 263429–263435, 263436, and 263437, respectively.

## Supplementary Figures

**Supplementary Figure S1.**
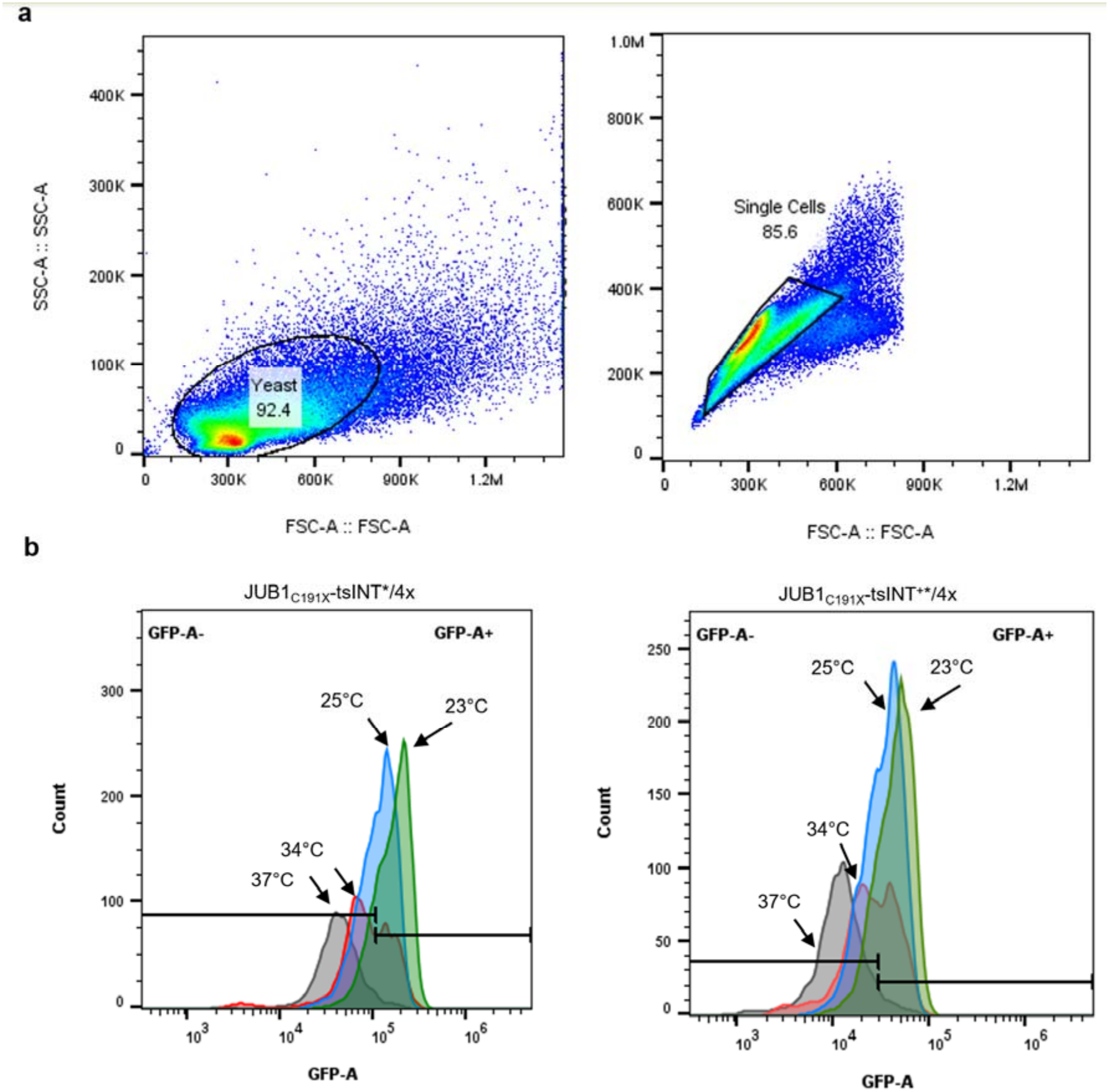
Flow cytometry gating strategy. A representative sample, JUB1C191X-GAL4AD/4X, is shown. Yeast cells were first gated based on forward scatter (FSC) and side scatter (SSC) to exclude debris and retain the main cell population. The selected population was then further gated using FSC-H versus FSC-A to exclude doublets and aggregates and to obtain the single-cell population. The resulting single cells were used for subsequent fluorescence analysis. The same gating strategy was applied to all samples. B:GFP fluorescence distributions of JUB1C191X-tsINT/4x* and JUB1C191X-tsINT/4x** cells cultured at 23, 25, 34, and 37 °C. Following the gating steps described in (A), cells were classified as reporter-negative (GFP-A−) or reporter-positive (GFP-A+) according to the indicated GFP fluorescence gate. Overlaid histograms show the distribution of GFP fluorescence at each temperature and the separation between GFP-A− and GFP-A+ populations.

**Supplementary Figure S2.**
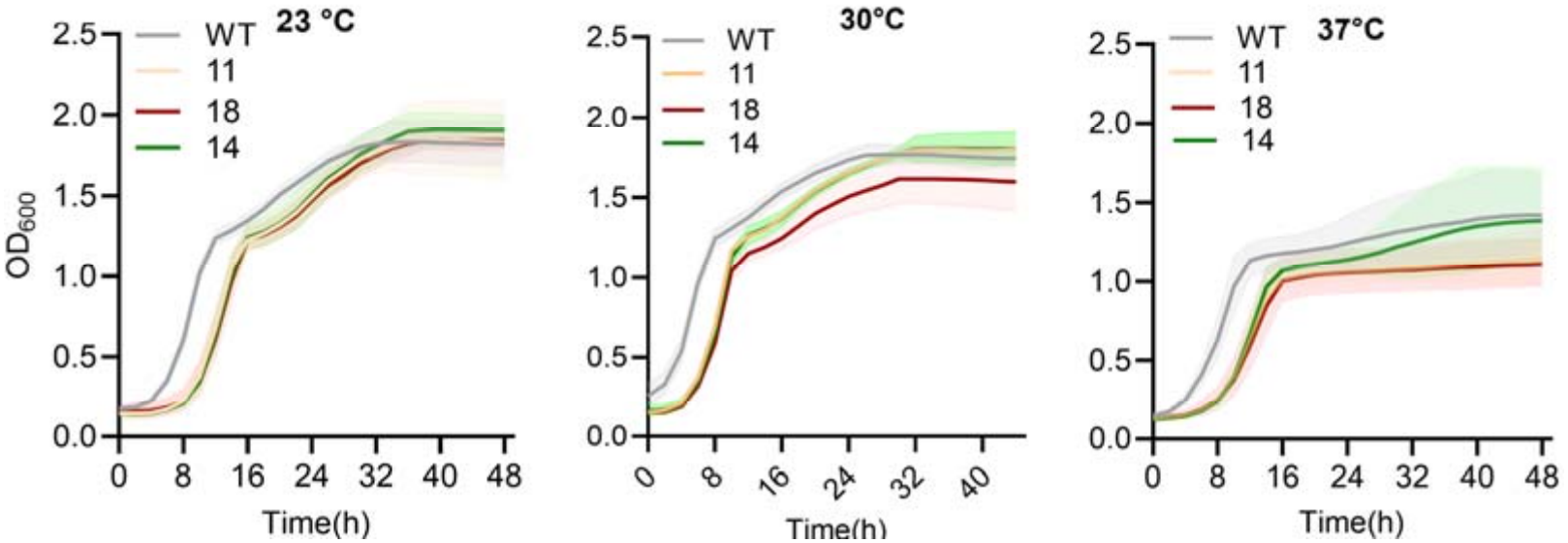
Growth of selected ts-synTF strains at different cultivation temperatures. Growth profiles of WT cells and strains carrying ts-synTF constructs 11, 14, and 18 were monitored at 23 °C (induced), 30 °C (yeast normal growth temperature), and 37 °C (non-induced) by measuring OD_600_ over 48 h. Solid lines represent the mean OD₆₀₀ values, and shaded areas indicate the variation among biological replicates. Abbreviations: h, hour; OD_600_, optical density at 600 nm; ts-synTF, temperature-switchable synthetic transcription factor; WT, wild-type. Full data are shown in **Supplementary Data S5**.

**Supplementary Figure S3.**
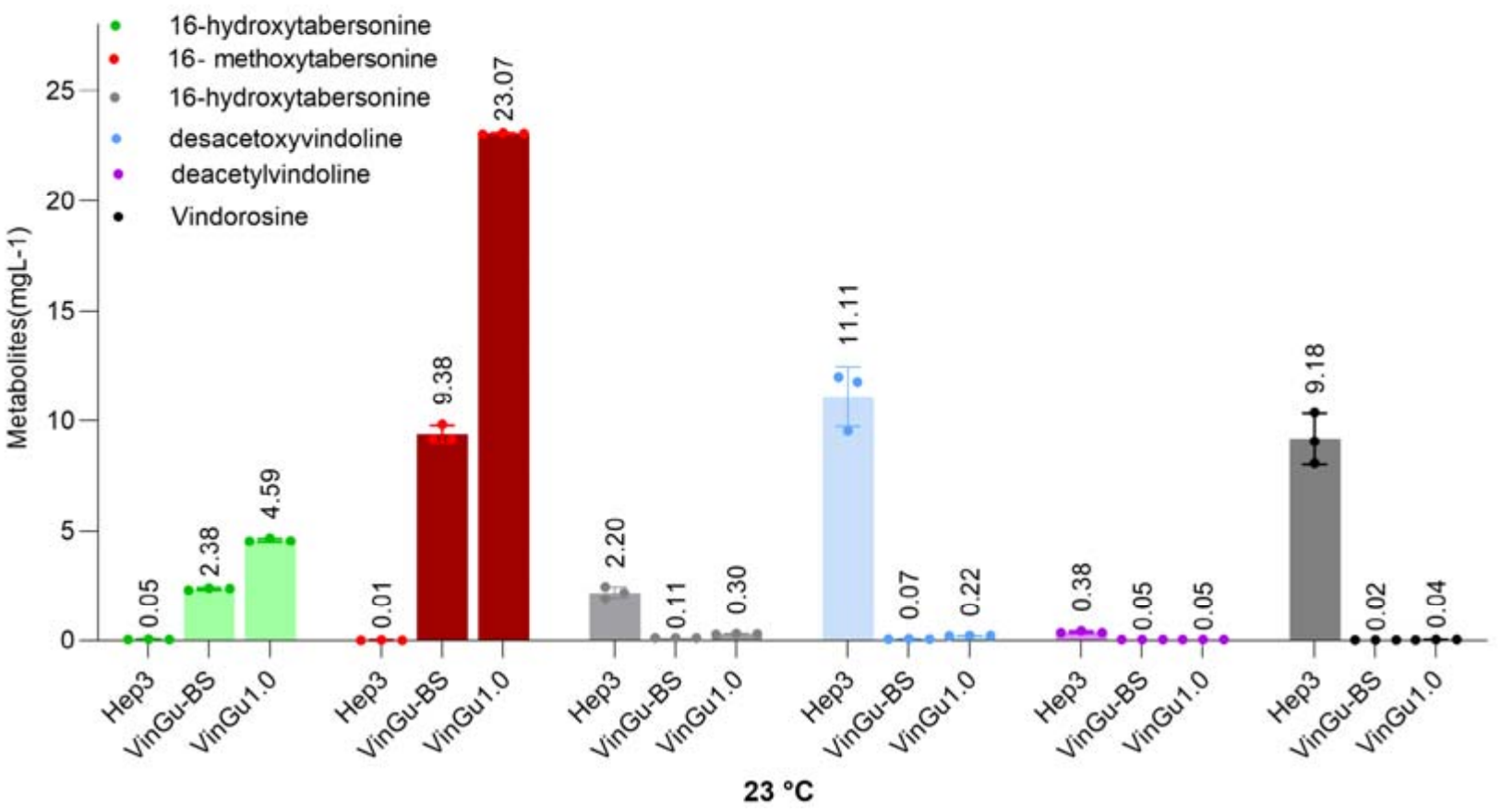
Intermediate metabolite profiles of Hep3, VinGu-BS, and VinGu1.0 after 120 h. Extracellular concentrations of pathway intermediates and the competing product vindorosine after cultivation at 23 °C. Hep3[21b] carries the constitutively regulated vindoline pathway; VinGu-BS carries the synthetic-promoter pathway without ts-synTFs; VinGu2.0 carries the temperature-switchable synTFs and corresponding synthetic promoter-derived vindoline pathway genes, plus one copy of *T3O* controlled by a synthetic promoter carrying six copies of a synTF binding site (see **Table 1**). Green, 16-hydroxytabersonine; red, 16-methoxytabersonine; grey, 16-hydroxytabersonine; blue, deacetoxyvindoline; purple, deacetylvindoline; black, vindorosine. Bars represent means; individual points represent biological replicates, and error bars indicate ± SD. Values above bars indicate mean concentrations (mg L⁻¹). Abbreviations: ts-synTF, temperature-switchable synthetic transcription factor; T3O, tabersonine 3-oxygenase.Full data are shown in **Supplementary Data S6**.

**Supplementary Figure S4.**
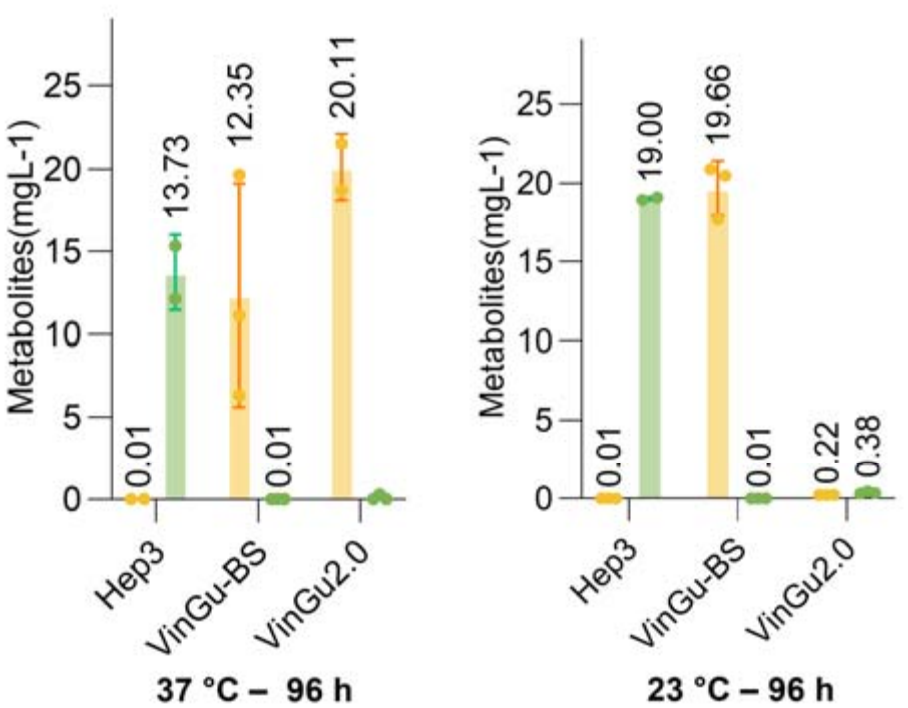
Tabersonine depletion and vindoline production by VinGu2.0 after 96 h. Extracellular tabersonine and vindoline concentrations in Hep3, VinGu-BS, and VinGu2.0 after cultivation at 37 °C (left) or 23 °C (right). Hep3[21b] carries the constitutively regulated vindoline pathway; VinGu-BS carries the synthetic-promoter pathway without ts-synTFs; VinGu2.0 carries temperature-switchable synTFs and corresponding synthetic promoter-derived vindoline pathway genes, plus one copy of *T3O* controlled by a synthetic promoter with six copies of a synTF binding site (see **Table 1**). Orange, tabersonine; green, vindoline. Bars represent means; individual points represent biological replicates, and error bars indicate ± SD. Values above bars indicate mean concentrations (mg L⁻¹). Abbreviations: ts-synTF, temperature-switchable synthetic transcription factor; T3O, tabersonine 3-oxygenase. Full data are shown in **Supplementary Data S7**.

**Supplementary Figure S5.**
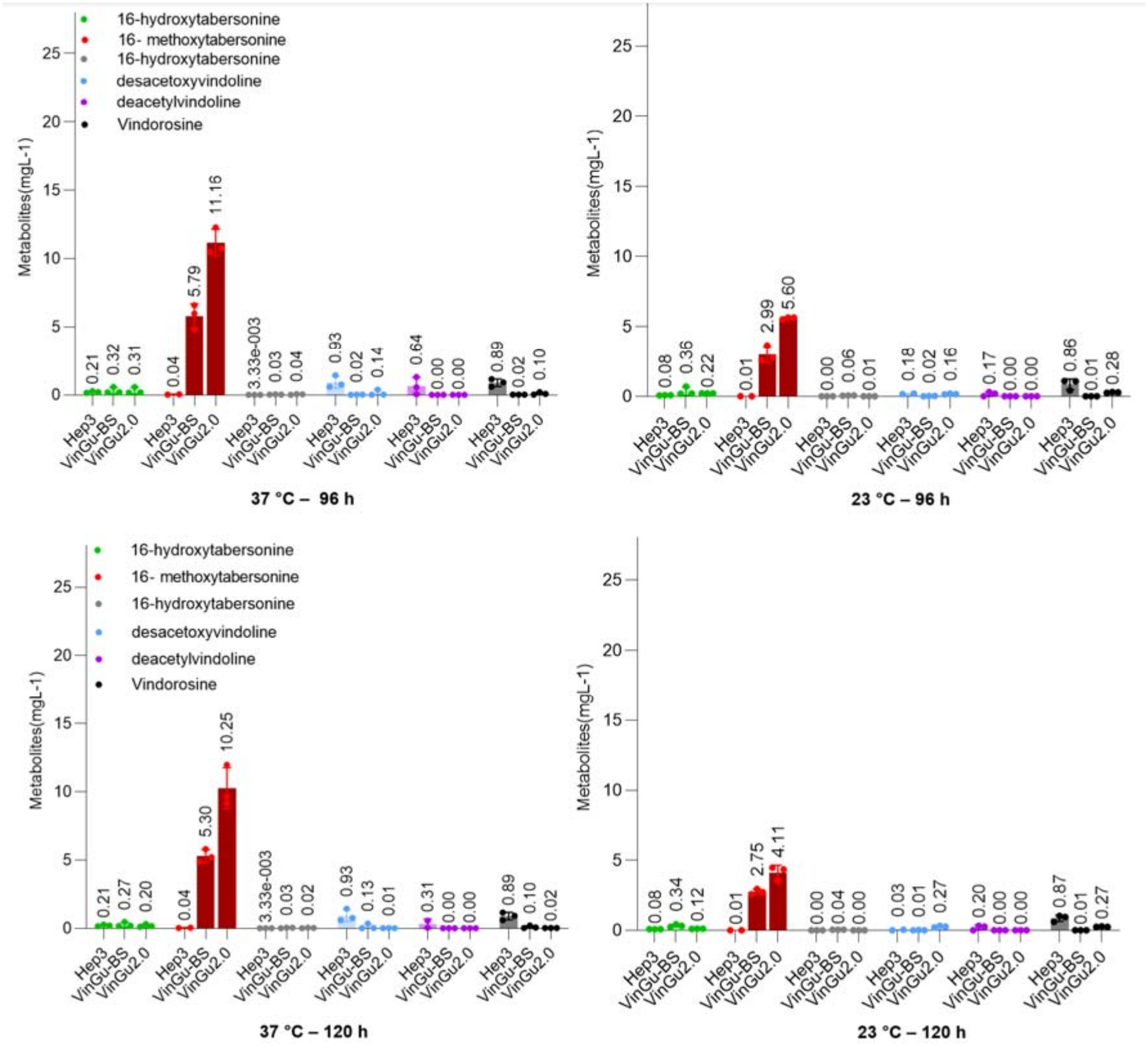
Intermediate metabolite profiles of Hep3, VinGu-BS, and VinGu2.0 after 96 and 120 h. Extracellular concentrations of pathway intermediates and vindorosine after cultivation at 37 °C (left) or 23 °C (right) for 96 h (top) or 120 h (bottom). Hep3[21b] carries the constitutively regulated vindoline pathway; VinGu-BS carries the synthetic-promoter pathway without ts-synTFs; VinGu2.0 carries temperature-switchable synTFs and corresponding synthetic promoter-derived vindoline pathway genes, plus an additional copy of T3O controlled by a synthetic promoter with six copies of a synTF binding site (see **Table 1**). Green, 16-hydroxytabersonine; red, 16-methoxytabersonine; grey, 16-hydroxytabersonine; blue, deacetoxyvindoline; purple, deacetylvindoline; black, vindorosine. Bars represent means; individual points represent biological replicates, and error bars indicate ± SD. Values above bars indicate mean concentrations (mg L⁻¹). Abbreviations: ts-synTF, temperature-switchable synthetic transcription factor; T3O, tabersonine 3-oxygenase. Full data are shown in **Supplementary Data S8**.

## Supplementary Information

### Construction of ts-synTFs library

Previously, expression constructs pFM003B-JUB1 (NLS-JUB1-GAL4AD)[6a] were used as templates for constructing synthetic transcription factor (synTF) reporter systems. The plasmid originally contained a *LacI* cassette because the TF promoter contained *lacO* sequences. The plasmid backbone was linearized within the *LacI* region by *Sma*I digestion, and a reporter module consisting of four copies of the JUB1 binding site (4XBS), a minimal CYC1 promoter, and yeGFP was PCR-amplified from previously described reporter plasmids pGN005B-4XBS-JUB1[6a] using primers SG0001 and SG0002. The amplified fragment was inserted at the *Sma*I cleavage site by HiFi assembly, thereby disrupting the lacI region and resulting in plasmid pSG01(NLS-JUB1-GAL4AD/4X). Following sequence verification, plasmid pSG01 was linearized with *Pme*I, which cuts within the *ura3-52* homology region, and transformed into the yeast strain YPH500. Targeted genomic integration occurred at the *ura3*–52 locus via homologous recombination. We selected positive transformants on SD–Trp medium and confirmed them by colony PCR and sequencing.

To identify suitable insertion sites for intein-mediated regulation, N-extein (YVG) and C-extein (GER) sequences were introduced at different cysteine residues of JUB1 by site-directed mutagenesis. Using pSG01 as the template, the Cys78, Cys114, Cys162, and Cys191 sites were modified using primer pairs SG0003/ SG0004, SG0005/ SG0006, SG0007/ SG0008, and GN0009/GN0010, respectively. The resulting PCR products were treated with *DpnI* to remove the template plasmid and assembled by HiFi assembly, generating plasmids pSG02–pSG05. Screening of the resulting constructs indicated that extein insertion at C114, C162, and C191 of JUB1 preserved transcriptional activity.

Temperature-sensitive intein variants derived from the VMA^L212P^ intein[12b] of *S. cerevisiae* were subsequently introduced into the permissive insertion sites. Two variants, tsINT^+^ (T78P) and tsINT*(DSD439-440-441GEP), were synthesized by BioCat (Germany). For insertion of the individual tsINT^+^ and tsINT* variants, the recipient plasmids were linearized by reverse PCR using primers containing 20-bp overlaps with the intein sequence, followed by HiFi assembly with the corresponding synthesized intein fragment. For the Cys114 insertion site, primers SG0011 and SG0012 were used for reverse PCR. The same strategy was used for the Cys162 and Cys191 insertion sites using primer pairs SG0013/ SG0014 and SG0015/ SG0016, respectively. The combined tsINT^+^* variant, carrying both the T78P substitution and the DSD439–441GEP mutation, was generated by PCR-based mutagenesis. For the Cys114 construct, the plasmid backbone was amplified by reverse PCR using primers SG0011 and SG0012. The tsINT* sequence was amplified in two overlapping fragments using primer pairs SG0017/ SG0018 and SG0019/ SG0020, with the mutagenic primers introducing the T78P substitution. The three PCR fragments were subsequently assembled by HiFi assembly. The resulting plasmids, pSG06–pSG14, were transformed into YPH500 as described above.

For further optimization, intein insertion at JUB1_C191_ was selected for downstream experiments. Reporter and expression modules were subsequently separated into two plasmids. The reporter cassette containing 4XJUB1 BS–PCYC1min–yeGFP was removed from plasmids pSG13 and pSG14 by *Pac*I and *Not*I digestion, yielding the expression plasmids pSG15 and pSG16. To expand transcriptional activation possibilities, the GAL4 activation domain (GAL4AD) was replaced with VPRAD, which was amplified from plasmid pFM159(dCas9-VPR)[23] using primers SG0021 and SG0022 and assembled into the plasmids pSG15 and pSG16 by HiFi assembly, generating pSG17 and pSG18. GFP reporter plasmids pSG19, pSG20, pSG21, and pSG22, harboring one to four copies of the JUB1 binding site[6a], were used to evaluate transcriptional output. Six copies of the JUB1 binding site were amplified from pSG23 (synthesized by BioCat, Germany).

### Construction of plasmids and donors for vindoline pathway integration

Genes involved in the vindoline biosynthetic pathway, including tabersonine 16-hydroxylase 1 and 2 (*T16H1*, *T16H2*), tabersonine 16-O-methyltransferase (*16OMT*), tabersonine 3-oxygenase (*T3O*), tabersonine 3-reductase (*T3R*), 16-methoxy-2,3-dihydro-3-hydroxytabersonine N-methyltransferase (*NMT*), deacetoxyvindoline 4-hydroxylase (*D4H*), deacetylvindoline O-acetyltransferase (*DAT*) from Catharanthus roseus, and NADPH-cytochrome P450 reductase 2 (*ATR2*) from Arabidopsis thaliana, were obtained on plasmids provided by Vincent Courdavault (Université de Tours, France)[21b]. These plasmids contained approximately 500 bp homologous arms upstream and downstream of target chromosomal loci.

To enable regulation by synthetic transcription factors, constitutive promoters in the original constructs were replaced with synthetic promoters containing 2×, 3×, 4×, or 6× JUB1 binding sites fused to a minimal *CYC1* promoter (CYC1min). The resulting plasmids included pSG24(pDPTA111-3XJUB1 BS-P_CYC1min_-T16H1-4XJUB1 BS-P_CYC1min_-16OMT), pSG25(pDPTA125-4XJUB1 BS-P_CYC1min_-D4H-6XJUB1 BS-P_CYC1min_-DAT), pSG26(pDPAC113-2XJUB1 BS-P_CYC1min_-D4H-6XJUB1 BS-P_CYC1min_-DAT), pSG27(pPEAC115-4XJUB1 BS-P_CYC1min_-NMT-4XJUB1 BS-P_CYC1min_-T3R), pSG28(pDPAC124-4XJUB1 BS-P_CYC1min_-16OMT-6XJUB1 BS-P_CYC1min_-T3O), pSG29(pPETA102-6XJUB1 BS-P_CYC1min_-T16H2-4XJUB1 BS-P_CYC1min_-ATR2), and pSG30 (pPETA104-6XJUB1 BS-P_CYC1min_-D4H-4XJUB1 BS-P_CYC1min_-DAT). The constructs were assembled as follows.

For pSG24(pDPTA111-3XJUB1 BS-P_CYC1min_-T16H1-4XJUB1 BS- P_CYC1min_-16OMT), a fragment containing *T16H1* and the *XI-1* integration region was amplified from pDPTA111-T16H1/16OMT[21b] using primers SG0023 and SG0024. The 16OMT fragment was amplified from pDPAC124-16OMT/T3O[21b] using primers SG0025 and SG0026. The 4XJUB1 BS-CYC1min promoter was amplified from pSG22 using primers SG0027 and SG0028, while the 3XJUB1 BS-CYC1min promoter was amplified from pSG21 using primers SG0029 and SG0030. The LEU selection marker was amplified from pL1B_lc[20], using primers SG0031 and SG0032. The PCR fragments were assembled by HiFi assembly.

For pSG25 (pDPTA125-4XJUB1 BS-P_CYC1min_-D4H-6XJUB1 BS-P_CYC1min_-DAT), the backbone containing D4H and the *XII-5* integration region was amplified from pDPTA125-D4H/DAT[21b] using primers SG0033 and SG0034. The 4XJUB1 BS-CYC1min promoter was amplified from pSG22 using primers SG0035 and SG0036. The DAT-tPGI1 fragment was amplified from pDPTA125-D4H/DAT using primers SG0037 and SG0038, and the 6×JUB1 BS-CYC1min promoter was amplified from pSG23 using primers SG0039 and SG0040. The fragments were assembled by HiFi assembly.

For pSG26 (pDPAC113-2×JUB1 BS-P_CYC1min_-D4H-6×JUB1 BS-P_CYC1min_-DAT), the backbone containing D4H and the *XI-3* integration region was amplified from pDPAC113-D4H/DAT[21b] using primers SG0041 and SG0034. The 2XJUB1 BS-CYC1min promoter was amplified from pSG20 using primers SG0035 and SG0036. The DAT-tPGI1 fragment was amplified from pDPTA125-D4H/DAT[21b] using primers SG0037 and SG0038, and the 6XJUB1 BS-CYC1min promoter was amplified from pSG23 using primers SG0039 and SG0040. The fragments were assembled by HiFi assembly.

For pSG27 (pPEAC115-4XJUB1 BS-P_CYC1min_-NMT-4XJUB1 BS-P_CYC1min_-T3R), the backbone containing NMT and the *XI-5* integration region was amplified from pPEAC115-NMT/T3R[21b] using primers SG0033 and SG0042. The two 4XJUB1 BS-CYC1min promoter fragments were amplified from pSG22 using primer pairs SG0039 / SG0043 and SG0044/GN0045, respectively. The T3R-tENO2 fragment was amplified from pPEAC115-NMT/T3R[21b] using primers SG0046 and SG0047. All fragments were assembled by HiFi assembly.

For pSG28 (pDPAC124-4XJUB1 BS-P_CYC1min_-16OMT-6XJUB1 BS-P_CYC1min_-T3O), the backbone containing NMT and the *XII-4* integration region were amplified from pDPAC124-16OMT/T3O[21b] using primer SG0048 and SG0049, the fragment 160MT-tCYC1 were also amplified from this plasmid using primers SG0050 and SG0026. The 4XJUB1 BS-CYC1min promoter was amplified from pSG22 using primers SG0027 and SG0051, and the 6XJUB1 BS-CYC1min promoter was amplified from pSG23 using primers SG0052 and SG0053. The fragments were assembled by HiFi assembly.

For pSG29 (pPETA102-6XJUB1 BS-P_CYC1min_-T16H2-4XJUB1 BS-P_CYC1min_-ATR2), the backbone containing T16H2 and the *X-2* integration region were amplified from pPETA102-T16H2/ATR2[21b] using primers SG0054/ SG0055 and the fragment ATR2-tENO2 amplification using primers SG0056/SG0057. The 4XJUB1 BS-CYC1min promoter was amplified from pSG22 using primers SG0058 and SG0059, and the 6×JUB1 BS-CYC1min promoter was amplified from pSG23 using primers SG0052 and SG0060. The fragments were assembled by HiFi assembly.

For pSG30 (pPETA104-6XJUB1 BS-P_CYC1min_-D4H-4XJUB1 BS-P_CYC1min_-DAT), the D4H/DAT-containing backbone was amplified from pPETA104-D4H/DAT[21b] using primers SG0038 and SG0034. The 4XJUB1 BS-CYC1min promoter was amplified from pSG22 using primers SG0040 and SG0061, and the 6XJUB1 BS-CYC1min promoter was amplified from pSG23 using primers SG0036 and SG0028. The fragments were assembled by HiFi assembly. For genomic integration, we generated donor DNAs by restriction digestion or PCR amplification from the corresponding plasmids. The plasmid pDPTA111-3XJUB1 BS-T16H1-4XJUB1 BS-16OMT-LEU was linearized with *Not*I and integrated into yeast by homologous recombination. The remaining pathway modules were introduced in two rounds using a multiplex CRISPR–Cas9 integration strategy targeting previously described genomic loci[30].

Guide RNA helper plasmids pCfB3052 and pCfB3053 (Addgene plasmids #73295 and #73294) were modified to carry alternative selection markers (URA3 and KanMX). For pCfB3052, the URA3 marker was amplified from pSG23 using primers SG0062 and SG0063 and assembled into *Nco*I/*Not*I-digested pCfB3052 by HiFi assembly. For pCfB3053, the KanMX marker was amplified from Addgene plasmid #78231 using primers SG0064 and SG0065 and assembled into *Nco*I/*Not*I-digested pCfB3053 by HiFi assembly. We designated the resulting plasmids pSG31 and pSG32, respectively. Donor DNAs were PCR-amplified and co-transformed with the corresponding gRNA helper plasmids using the lithium acetate transformation method, with a donor-to-plasmid ratio of approximately 5:1. This resulted in the intermediate strain VinGu-BS.

For construction of temperature-switchable transcriptional regulation systems, ts-synTF expression plasmids pSG33 and pS34 were subsequently integrated into the pathway strain, VinGu-BS. The plasmid pSG33 was constructed from pSG16 (NLS-JUB1_C191ex_-tsINT^+^*-GAL4AD) by *Pci*I digestion to obtain the vector backbone. A fragment containing pGAL1-NLS-JUB1_C191ex_-tsINT-GAL4AD-CYC1t was amplified from pSG15 using primers SG0066 and SG0067, then assembled into the backbone using HiFi assembly. We linearized the resulting construct with *Pme*I for integration into yeast strain VinGu-BS. To further enhance transcriptional activation, we generated a second ts-synTF construct containing VPRAD. To this end, we removed the reporter cassette from pSG23 by *Pac*I and *Xho*I digestion, amplified fragments encoding pGAL1-NLS-JUB1_C191ex_-tsINT variants-VPRAD from pSG17 (SG0068, SG0069) and pSG18 (SG0070, SG0071), respectively, and assembled them into the digested pSG23 backbone using HiFi assembly to yield pSG34. We linearized this construct with *AatI*I and integrated it into the strain obtained above, yielding the final vindoline-producing strain VinGu1.0.

### Construction of T3O-overexpressing strains

Initial fermentation experiments showed no detectable vindoline production, together with accumulation of upstream pathway intermediates. This indicated that T3O activity might be limiting vindoline production. To increase T3O expression, plasmid pSG35 was constructed. The T3O expression cassette was amplified from pSG28 using primers SG0072 and SG0073 and assembled into *XhoI-* and *Bgl*II-digested pIV002[31] by HiFi assembly. The integration fragment was then amplified using primers SG0074 and SG0075 and introduced into the *H2*[31] locus of VinGu1.0 by homologous recombination. The resulting strain was designated VinGu2.0.

Vindoline became detectable in VinGu2.0, but the production level remained low. An additional copy of T3O was therefore introduced to further increase its expression. Plasmid pSG36 was constructed by digesting pIV003[31] and pSG35 with *Xho*I and *Not*I, followed by T4 DNA ligation. The integration fragment was amplified using primers SG0076 and SG0077 and integrated into the *H5*[31] locus of VinGu2.0 by homologous recombination. This strain was designated VinGu3.0.

